# A unifying physiological theory of bacterial lag and antibiotic persistence

**DOI:** 10.64898/2026.12.29.777235

**Authors:** Ahmed Abdullah, Martin Wu

## Abstract

Bacterial persistence enables genetically susceptible cells to survive prolonged antibiotic exposure, yet what determines how many cells persist and how long they survive remains poorly understood. Here, we develop a maximum-entropy framework in which persistence emerges from continuous cell-to-cell variation in metabolic rate and recovery workload. The model generates power-law-like lag-time distributions and multiphase antibiotic killing without requiring distinct physiological subpopulations. It predicts that metabolic heterogeneity and baseline recovery workload strongly influence the fraction of surviving cells, whereas mean excess recovery workload, expressed as recovery time at the minimum metabolic rate, determines the characteristic persistence timescale. The framework accounts for published single-cell lag-time and ampicillin survival data, as well as colony-appearance distributions across two species. Our extended time-kill experiments favor the predicted exponential cutoff over a persistent power-law tail, consistent with the hypothesis of a positive lower bound on effective metabolic rate. Model fits further suggest that progressive nutrient depletion increases persistence primarily by narrowing the distribution of metabolic rates toward its lower bound and increasing the relative contribution of baseline workload, with comparatively little change in the persistence timescale. By linking diverse survival phenotypes to common physiological determinants, our framework provides a basis for testing the origins, extent and duration of bacterial persistence.

## Introduction

Microbial populations exhibit remarkable phenotypic heterogeneity even under uniform environmental conditions. One striking manifestation is variation in lag time—the interval between exposure to growth-permissive conditions and growth resumption. In clonal bacterial populations, single-cell lag times can span orders of magnitude, from minutes to days (Balaban et al., 2004; Şimşek and Kim, 2019; Moreno-Gámez et al., 2020). Cells with exceptionally long lag times can survive bactericidal antibiotic exposure despite remaining genetically susceptible, contributing to antibiotic persistence. Such survivors have been implicated in treatment failure and relapsing infections (Lewis, 2007). Changes in single-cell lag-time distributions can also confer antibiotic tolerance at the population level (Fridman et al., 2014). Although tolerance and persistence are conventionally distinguished by whether enhanced survival characterizes the population broadly or only a fraction of it (Balaban et al., 2019), both may arise from common physiological determinants of growth resumption. Beyond antibiotic exposure, variation in recovery time may provide a bet-hedging strategy, buffering populations against environmental fluctuations and preserving their capacity to recover from adverse conditions (Kussell et al., 2005). Understanding the origins of lag-time heterogeneity is therefore important for both microbial ecology and infectious disease biology.

Persistence has traditionally been viewed as a phenotypic switch between a normal growing state and a slow-growing or dormant persister state (Balaban et al., 2004). This framework explains the characteristic biphasic time-kill curve, in which most cells are rapidly killed while a small fraction survives much longer. However, single-cell studies have revealed extensive variation in metabolic activity and physiological state within clonal populations (Kiviet et al., 2014; Conlon et al., 2016; Pu et al., 2019; Manuse et al., 2021). Persistence may therefore emerge from continuous physiological heterogeneity without requiring a discrete cellular state.

Persistence has also been linked to diverse molecular processes, including toxin–antitoxin systems, the stringent response, ATP depletion and protein aggregation, yet no single mechanism appears to account for it across species and environments (Harms et al., 2016; Van den Bergh et al., 2017). This mechanistic diversity raises a fundamental question: can we identify general physiological principles through which these different mechanisms influence recovery and survival?

Classical models of bacterial lag describe the physiological adaptation preceding population growth, while stochastic extensions connect population behavior to individual-cell lag times (Baranyi and Roberts, 1994; Baranyi, 2002). Direct single-cell measurements and automated colony imaging have revealed broad, right-skewed lag-time distributions (Dupont and Augustin, 2009; Levin-Reisman et al., 2010; Vulin et al., 2018). Şimşek and Kim (2019) identified an extended power-law-like tail in growth-resumption times of starved *Escherichia coli* and showed that the measured distribution could account for survival during ampicillin exposure. Although these findings establish an important quantitative link between lag and persistence, the physiological determinants of the shape of these distributions remain poorly understood.

We propose that recovery time is governed by two fundamental physiological properties: the workload a cell must complete before resuming growth and the metabolic rate at which it performs that work. Recovery workload may reflect the need to replenish depleted macromolecular pools, synthesize enzymes, repair cellular damage, clear protein aggregates or reorganize metabolism (Bertrand, 2019; Cesar et al., 2022). Mechanistically distinct genetic and environmental perturbations may therefore influence recovery through the same physiological properties. Rather than model every molecular process, we use maximum information entropy (MaxEnt) to investigate how variation in these quantities translates into population-level recovery and survival. Given specified physiological variables, bounds and population means, MaxEnt selects distributions that maximize entropy subject to this information (Jaynes, 1957; De Martino et al., 2018).

Here, we derive lag-time and survival distributions from continuous variation in metabolic rate and recovery workload. We ask whether the emergence of long-lived persisters requires distinct physiological states, what determines the timescale of the persistence tail, and whether the factors controlling persistence level also determine its characteristic duration. We evaluate the framework using published single-cell recovery and antibiotic survival data and both published and new colony-appearance data. Our extended ampicillin time-kill experiments provide a more discriminating test of predicted persistence tail and allow us to examine how the determinants of persistence change during progressive nutrient depletion. Our aim is not merely to describe persistence dynamics, but to identify general physiological principles and establish experimentally testable links between recovery and population survival.

## Results

### Continuous physiological heterogeneity generates broad lag-time distributions

We consider growth resumption as a physiological recovery process. A cell must complete an amount of work, *W*, before resuming growth, at an effective metabolic rate, ε, averaged over the recovery interval. Its lag time, *T*, is therefore

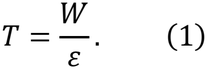

This relationship identifies two routes to prolonged lag: greater workload or a lower effective metabolic rate. We hypothesize that recoverable cells share a positive lower bound on effective metabolic rate, reflecting the minimum physiological capacity required to complete recovery. For cells of the same strain recovering under identical growth-permissive conditions, we assume that the bound is independent of prior physiological history. We normalize the common lower bound to one, expressing workload as recovery time at that rate. We further distinguish a shared baseline workload, *w*_0_, from additional workload that varies among cells.

Applying MaxEnt to metabolic rate above its lower bound and excess workload gives exponential distributions. We assume these quantities vary independently. Three physiologically interpretable parameters govern the lag-time distribution: λ, which determines both the mean (1 + 1/λ) and standard deviation (1/λ) of effective metabolic rate relative to its lower bound; μ, whose reciprocal is the mean excess workload; and *w*_0_, the baseline workload (Supporting Text S1).

Even simple distributions of these physiological quantities can generate broad recovery-time distributions. When λ ≪ 1 and baseline workload is sufficiently small, the lag-time density exhibits an intermediate power-law-like regime proportional to *t*^−2^. This behavior emerges naturally from the relationship between metabolic rate and recovery time (Eq. 1). The exponent of −2 is therefore a theoretical prediction of the model rather than an adjustable parameter. The intermediate regime disappears when λ is of order one or greater, while the distribution ultimately exhibits an exponential cutoff with characteristic timescale 1/μ (Supporting Text S2). Thus, rapid recovery in most cells and prolonged lag in a minority can emerge from continuous physiological heterogeneity without requiring distinct cellular states.

### A common physiological model captures single-cell recovery

To test the predicted lag-time distribution against naturally occurring physiological heterogeneity, we reanalyzed single-cell growth-resumption data from starved *E. coli* (Şimşek and Kim, 2019). We jointly fitted two independent experiments (Data 1 and Data 3; 11,689 observed recovery events), both extending to approximately 20 h. We excluded Data 2 because its shorter observation range provided little information about long-lag cells (Materials and Methods).

To evaluate the performance of the MaxEnt framework, we compared it with an empirical exponential–power-law model introduced by Şimşek and Kim (2019), in which an initial exponential decline is followed by a power-law tail. The MaxEnt model captured the concentration of early recovery events and the broad distribution of later events with a single parameter set across both experiments (Fig. 1). The empirical model provided a better fit according to the nominal Akaike information criterion (AIC), with ΔAIC = 8.86 (Table 1).

**Figure 1.**
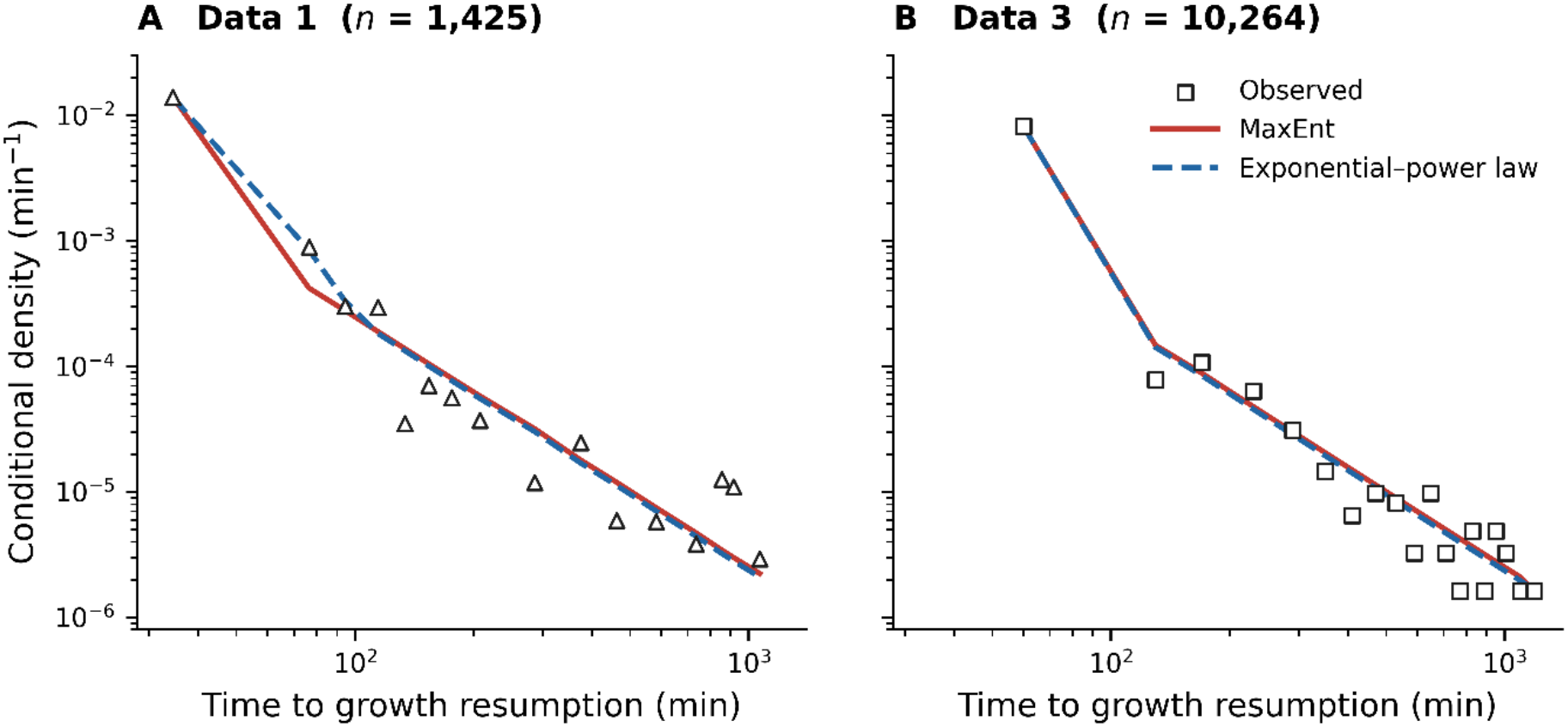
The MaxEnt model captures broad single-cell growth-resumption distributions in *E. coli*. (A) Data 1 (1,425 events) and (B) Data 3 (10,264 events) from Şimşek and Kim (2019). Open symbols show interval counts divided by the total count and interval width. Solid red and dashed blue lines connect predicted interval-averaged densities from the MaxEnt and exponential–power-law models, respectively. Each model was fitted jointly to both experiments with shared parameters, conditional on growth resumption by each experiment’s last reported imaging time. Both axes are logarithmic.

**Table 1.**
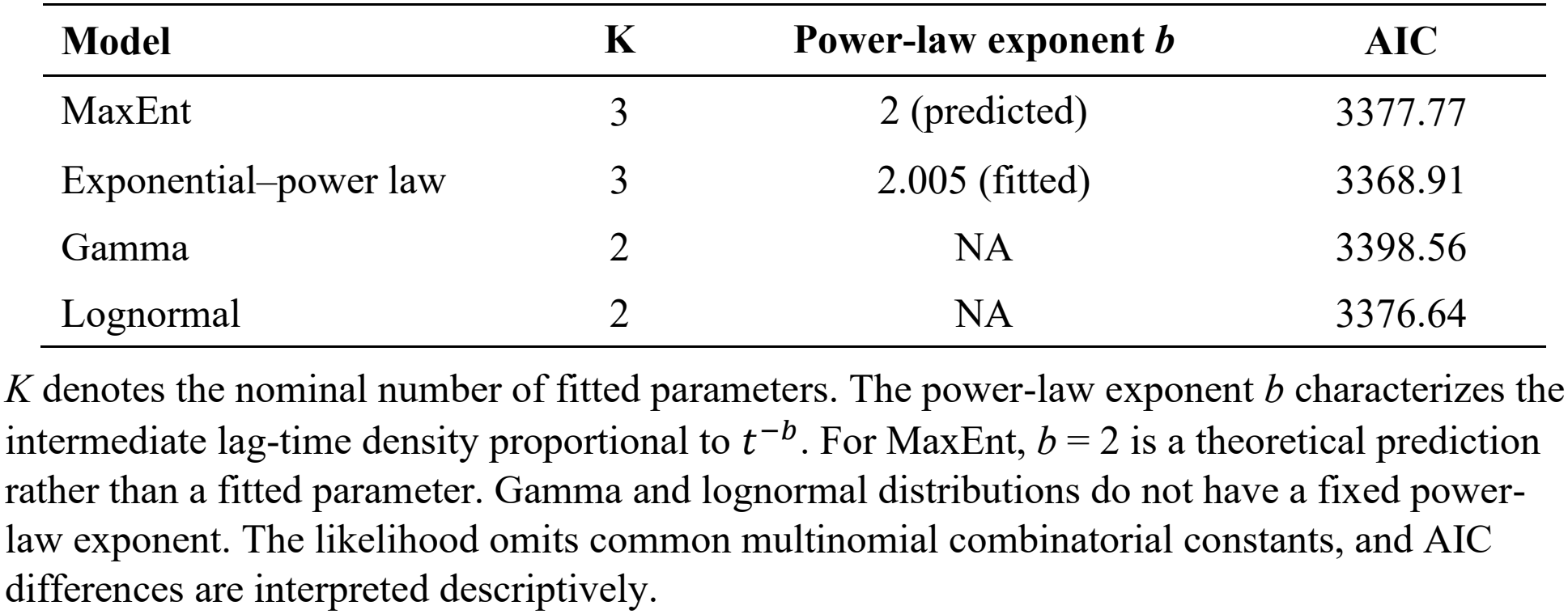
Comparison of lag-time models jointly fitted to published single-cell growth-resumption data.

| **Model** | **K** | **Power-law exponent *b*** | **AIC** |
|---|---|---|---|
| MaxEnt | 3 | 2 (predicted) | 3377.77 |
| Exponential–power law | 3 | 2.005 (fitted) | 3368.91 |
| Gamma | 2 | NA | 3398.56 |
| Lognormal | 2 | NA | 3376.64 |

*K* denotes the nominal number of fitted parameters. The power-law exponent *b* characterizes the intermediate lag-time density proportional to *t*<sup>−*b*</sup>. For MaxEnt, *b* = 2 is a theoretical prediction rather than a fitted parameter. Gamma and lognormal distributions do not have a fixed power-law exponent. The likelihood omits common multinomial combinatorial constants, and AIC differences are interpreted descriptively.

Notably, its freely estimated power-law exponent was 2.005, close to the MaxEnt prediction of 2. Constraining the empirical exponent to 2 had a negligible effect on the likelihood. Among conventional lag-time distributions, the lognormal model performed comparably to MaxEnt, whereas the gamma model fit less well (Table 1). The observed power-law-like behavior is therefore quantitatively consistent with MaxEnt.

Despite the large sample, most recovery events occurred within the first reported imaging interval (96.3% in Data 1 and 98.2% in Data 3). Consequently, the short-lag region is poorly resolved, and few observations characterize the long-lag tail. Although the framework describes the broad recovery distributions, the microscopy data alone cannot strongly discriminate among competing physiological explanations or resolve the predicted exponential cutoff.

### The framework extends across bacterial species and physiological conditions

We next asked whether the same physiological framework could describe delayed recovery across bacterial species and physiological conditions. Automated colony imaging provides a complementary measure of recovery at the single-cell level (Levin-Reisman et al., 2010, 2014). Because colony appearance includes both the founding cell’s lag and subsequent growth to the detection threshold, we extended the model to account for variation in post-lag growth (Materials and Methods).

We analyzed colony-appearance data from *E. coli* after 0–3 days of starvation, provided by Levin-Reisman and colleagues (2010), together with newly generated colony-appearance data from Gram-positive *Listeria innocua* cultures sampled after 15, 19 and 22 h of incubation. In both species, delayed recovery became more pronounced with increasing starvation duration or culture age. The long-time portion of the distribution broadened markedly: the median-to-99th-percentile span increased from approximately 120 to 1,500 min in *E. coli* and from 180 to 565 min in *L. innocua*.

Despite these differences, the MaxEnt model reproduced both the observed frequency distributions and rank-ordered appearance times across all seven conditions (Fig. 2; descriptive rank-based R^2^ = 0.933–0.994 for *E. coli* and 0.989–0.998 for *L. innocua*). Agreement across two phylogenetically distinct bacteria supports the framework’s applicability beyond a single species or condition.

**Figure 2.**
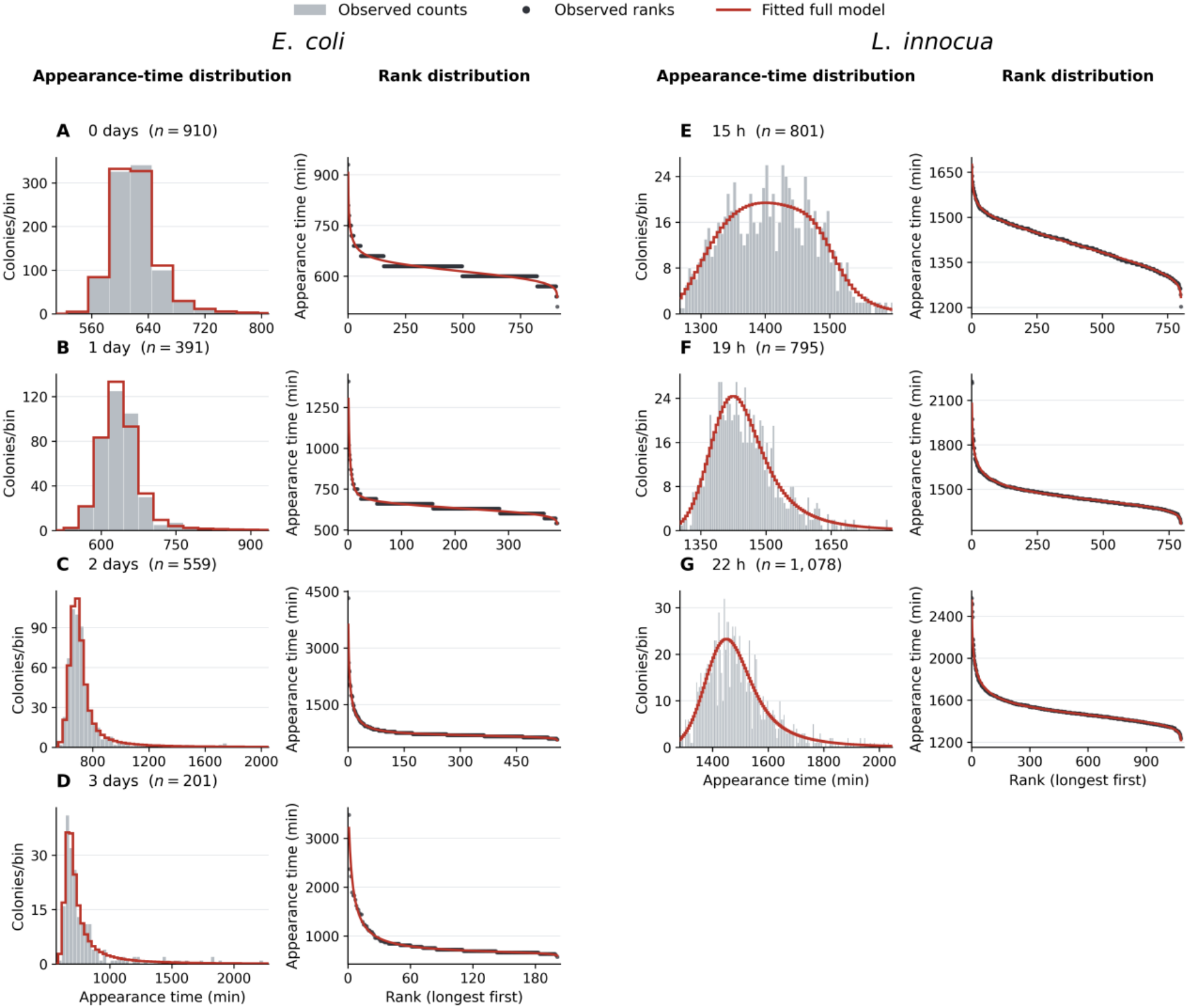
The MaxEnt model describes colony-appearance distributions across species and physiological conditions. (A–D) Colony-appearance times of *Escherichia coli* following 0–3 days of starvation (Levin-Reisman et al., 2010). (E–G) Colony-appearance times of *Listeria innocua* after 15, 19 and 22 h of culture incubation. Gray bars represent observed colony counts per interval and black points show observed appearance times ranked from longest to shortest. Red lines show the fitted MaxEnt model with normally distributed post-lag growth times. Fits use interval-based likelihoods conditional on appearance within the analysis window. Histograms show the central 98% of observations with a two-bin margin for clarity; rank plots include all observed colonies. The number of colonies analyzed is indicated by *n*.

### The same physiological framework generates distinct time-kill dynamics

When susceptibility to an antibiotic depends on growth resumption, variation in recovery time can also generate variation in survival. In the simplest case, a cell remains viable during lag but is killed immediately upon growth resumption. The fraction surviving at exposure time *t* is then the probability that the lag exceeds *t*. The model yields the analytical survival function

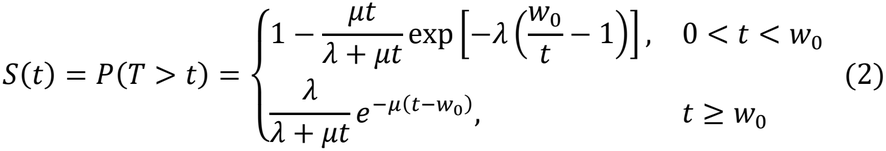

This survival law predicts distinct patterns of antibiotic killing (Fig. 3). In populations with high metabolic activity relative to its lower bound (*λ* ≪ 1) and negligible baseline workload relative to the early killing timescale (*w*_0_ ≪ *λ*/*μ*), the model predicts three well-separated regimes: rapid initial killing, an intermediate power-law-like transition and a slower exponential persistence tail. Together, these regimes generate the characteristic biphasic time-kill curve (Table 2; Fig. 3A). These are limiting behaviors, not obligatory phases: depending on the relative magnitudes of metabolic rate and baseline and excess workloads, individual regimes may become compressed, merge or remain experimentally unresolved. In populations with lower metabolic activity and substantial baseline workload, an initial recovery delay may instead precede a gradual approach to the persistence tail (Fig. 3B). Thus, continuous physiological heterogeneity can generate diverse killing patterns without distinct cellular subpopulations.

**Figure 3.**
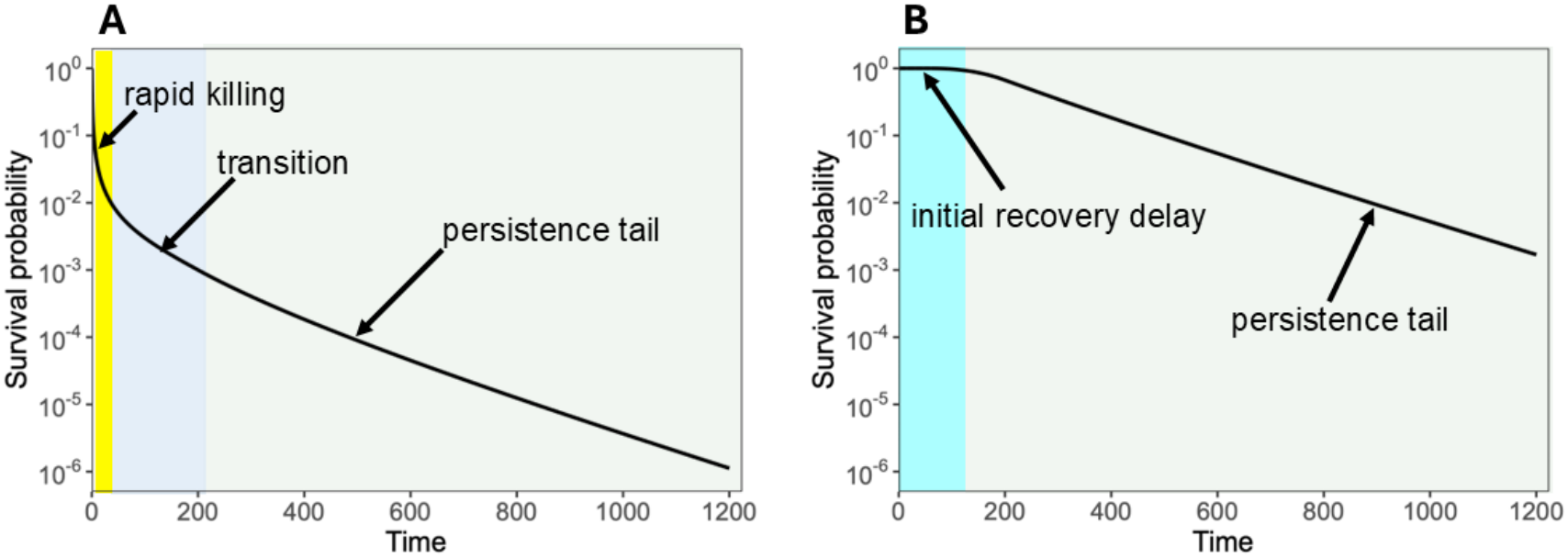
Time-kill dynamics predicted by the MaxEnt model. (A) In metabolically active populations with negligible baseline workload, survival exhibits an initial phase of rapid killing, an intermediate power-law-like transition, and a late exponential persistence tail. (B) In populations with lower metabolic activity and appreciable baseline workload, an initial recovery delay precedes a gradual transition toward the exponential persistence tail. In both cases, the asymptotic killing rate is determined by μ. Shaded regions indicate the predicted killing regimes.

**Table 2.** Asymptotic regimes of time-kill dynamics in the limit of high metabolic activity and negligible baseline workload (*λ* ≪ 1 and *w*_0_ ≪ *λ*/*μ*).

| **Phase** | **Asymptotic time range** | **Instantaneous population killing rate** | **Survival behavior** |
|---|---|---|---|
| Early rapid killing | *w*<sub>0</sub> ≪ *t* ≪ *λ*/*μ* | *μ*(1 + 1/*λ*) | Exponential |
| Intermediate transition | *λ*/*μ* ≪ *t* ≪ 1/*μ* | 1/*t* | Power law |
| Late persistence tail | *t* ≫ 1/*μ* | *μ* | Exponential |

The model distinguishes the physiological determinants of persistence level and duration. Mean metabolic rate and baseline workload influence early killing and the fraction of cells surviving a given exposure, while the mean excess workload also affects early survival. In contrast, the asymptotic killing rate approaches μ, independent of mean metabolic rate and baseline workload, given the assumed positive minimum metabolic rate. Thus, mean excess recovery workload, 1/μ, expressed in recovery-time units at that minimum rate, sets the characteristic persistence timescale (Supporting Text S2). A physiological change that increases the level of persistence need not proportionately increase its duration.

### Lag-time distributions predict antibiotic survival

We tested this quantitative link using the ampicillin time-kill data of Şimşek and Kim (2019). Both models captured the main survival patterns using the joint microscopy fits and the independently measured killing delay of 102 min, without fitting the time-kill data (Fig. 4A). The MaxEnt model provided closer agreement, with a root mean squared error (RMSE) on the log_10_ scale of 0.227, compared with 0.330 for the exponential–power-law model. This cross-assay prediction shows that a physiologically derived lag-time distribution retains the predictive capacity established by Şimşek and Kim (2019).

**Figure 4.**
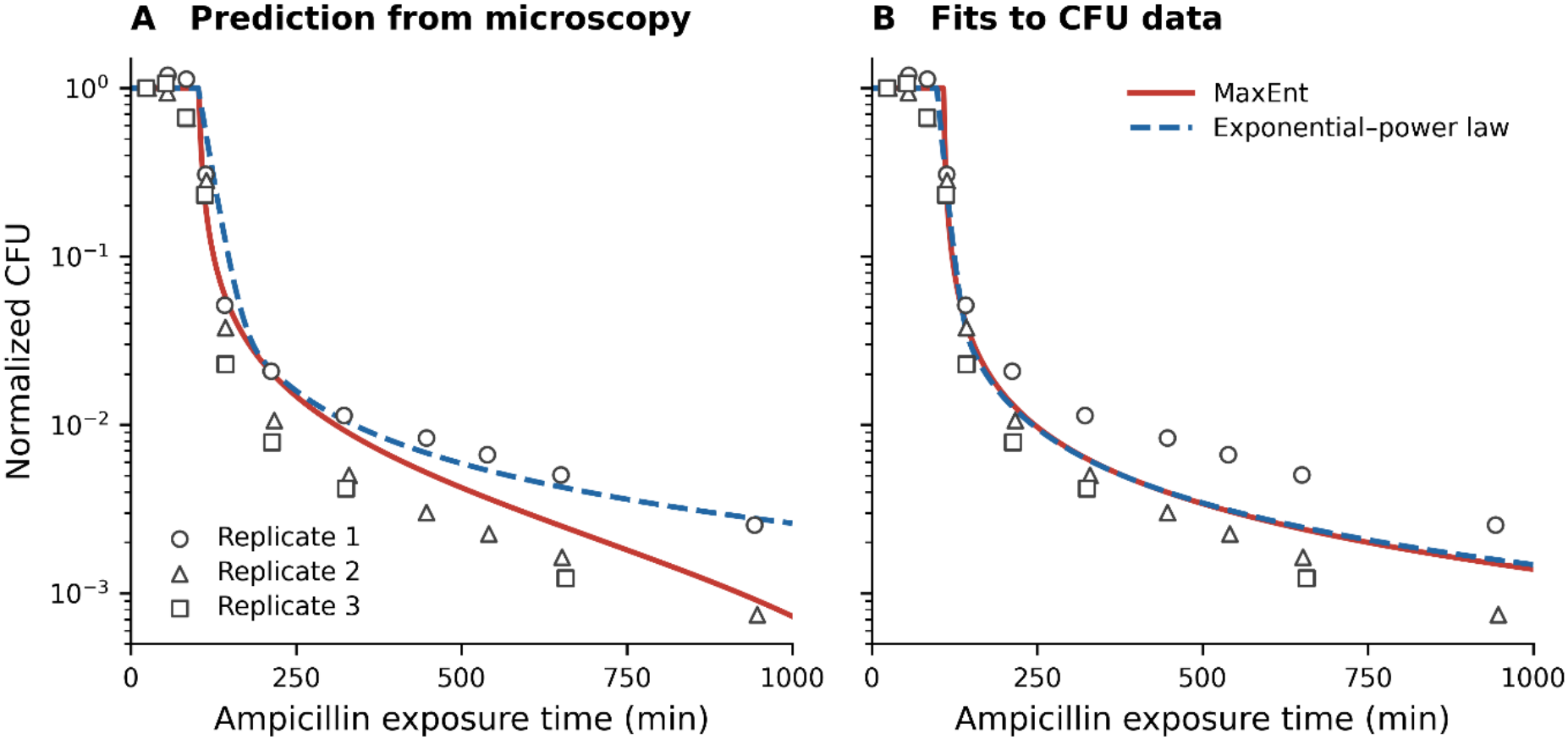
The MaxEnt lag-time model describes ampicillin time-kill curves in *E. coli*. Symbols are normalized CFU values from the three biological replicates in the supplementary dataset for Fig. 1 of Şimşek and Kim (2019). (A) Survival predictions from the joint microscopy fits to Data 1 and Data 3 using the independently measured killing delay (Δ = 102 min), without fitting to CFU. (B) Direct fits to replicate CFU measurements with shared lag-model parameters and an estimated Δ for each model. Solid red and dashed blue lines represent the MaxEnt and exponential–power-law models, respectively. The vertical axis is logarithmic.

Direct fits to the three CFU replicate series yielded similar agreement for both models (Fig. 4B; log_10_ RMSEs of 0.190 and 0.188 for MaxEnt and the exponential–power-law model, respectively). Estimated post-resumption killing delays of approximately 108 and 98 min were close to the independently measured value. Both models thus explain ampicillin survival over the published observation range, which is too short to distinguish the predicted exponential cutoff from a persistent power-law tail.

### Extended time-kill measurements support an exponential tail consistent with a metabolic lower bound

To distinguish the models’ late-time predictions, we performed extended ampicillin time-kill assays with *E. coli* HB101 cultures sampled after 3, 52 and 101 h of growth and nutrient depletion. Survival was monitored for up to 1,500 min in the 3- and 52-h cultures and 2,100 min in the 101-h culture. Persistence increased markedly with prolonged incubation, and the MaxEnt model closely described the survival trajectories at all three ages (Fig. 5A).

**Figure 5.**
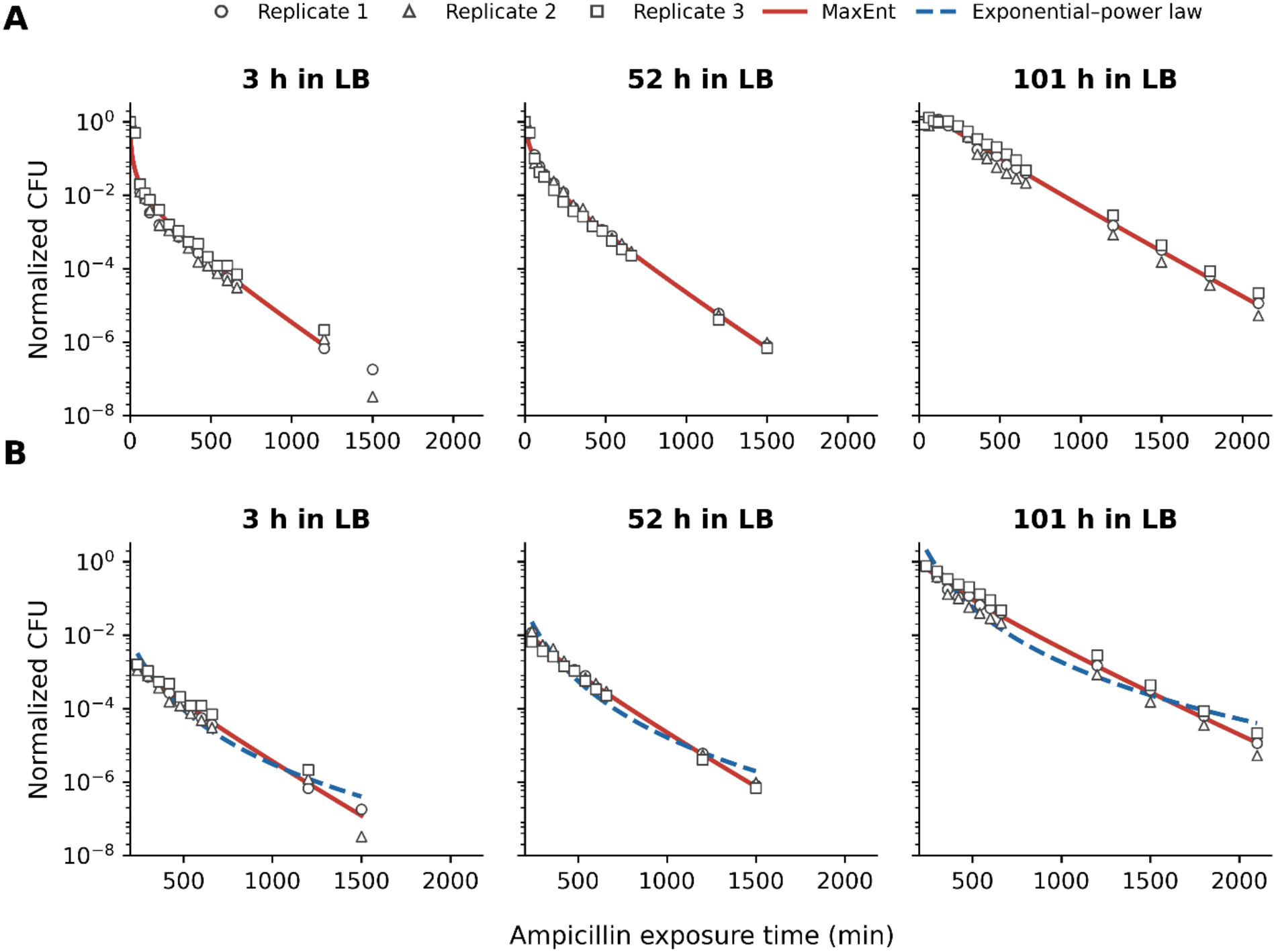
Extended ampicillin time-kill measurements reveal an exponential cutoff and changing recovery physiology in *E. coli* HB101. Cultures were sampled after 3, 52 or 101 h of incubation in LB. Open circles, triangles and squares show individual CFU measurements normalized to the time-zero CFU of each of three replicates. (A) Solid red curves are pointwise geometric means of separately fitted MaxEnt predictions, using the fixed 720-min recovery window; curves extend to the latest shared sampling time. Symbols beyond a curve fall outside the shared observation period. (B) Tail-only fits to observations at exposure times greater than 180 min. Solid red lines show the MaxEnt late-time form and dashed blue lines show the power-law branch of the exponential–power-law comparator, both accounting for the 720-min recovery window. Each tail fit shares shape parameters within a culture age and allows replicate-specific amplitudes; lines show their geometric-mean predictions. Both axes use the same scales within each panel row; the vertical axis is logarithmic. AIC comparisons and parameter summaries are given in Tables 3 and 4, respectively.

**Table 3.** Comparison of late-time HB101 survival models accounting for the finite recovery window.

| **Culture age (h)** | **n** | **MaxEnt AIC** | **Exponential–power law AIC** | **ΔAIC (comparator − MaxEnt)** |
|---|---|---|---|---|
| 3 | 29 | 22.66 | 65.80 | 43.14 |
| 52 | 30 | -30.25 | 59.80 | 90.05 |
| 101 | 36 | -0.63 | 88.29 | 88.92 |

The same observations (t > 180 min) were used for each comparison. AIC accounts for all estimated parameters, including model-specific shape parameters, three replicate-specific intercepts and a common residual variance (*K*=6 for MaxEnt and *K*=5 for the exponential–power-law tail).

**Table 4.** MaxEnt parameter estimates for HB101 time-kill curves across culture ages.

| **Culture age (h)** | **Mean normalized metabolic rate (1 + 1/λ)** | **Baseline workload (w<sub>0</sub>) (min)** | **Mean excess workload (1/μ) (min)** | **Workload ratio (w<sub>0</sub>μ)** |
|---|---|---|---|---|
| 3 | 89.2 ± 19.8 | 7.1 ± 5.5 | 158.6 ± 8.9 | 0.046 ± 0.038 |
| 52 | 17.2 ± 1.8 | 14.0 ± 10.1 | 162.1 ± 1.4 | 0.086 ± 0.063 |
| 101 | 1.41 ± 0.34 | 191.7 ± 9.9 | 191.4 ± 5.7 | 1.003 ± 0.078 |

Values are arithmetic means ± sample SD across three replicate-specific fits per culture age. Derived quantities were calculated for each replicate before averaging. Workload values are expressed in units of equivalent recovery time at the assumed minimum metabolic rate. The quantity 1 + 1/λ represents mean effective metabolic rate relative to the assumed common lower bound, while 1/λ represents the standard deviation of the normalized single-cell metabolic-rate distribution. The dimensionless quantity w<sub>0</sub>μ represents the ratio of baseline to mean excess workload and is independent of the minimum metabolic rate.

We compared late-time predictions by fitting both models to the same observations after 180 min of exposure (Fig. 5B). This cutoff was chosen to focus on the persistence tail, where exponential decay is expected to become increasingly dominant, and approximately corresponds to the characteristic timescale of exponential decay (1/μ) estimated from the full-curve HB101 fits. MaxEnt, which predicts a power-law-like transition followed by exponential decay, described the observed tails substantially better than the power-law branch of the exponential–power-law model. The AIC differences favoring MaxEnt were 43.1, 90.0 and 88.9 for the 3-, 52- and 101-h cultures, respectively (Table 3). The finite colony recovery window steepens the power-law tail but cannot generate an exponential cutoff. Omitting the recovery-window correction further increased the AIC differences favoring MaxEnt (44.8, 92.1 and 92.1 for the three culture ages, respectively), indicating that the correction makes the model comparison conservative. The extended measurements provide evidence for an exponential cutoff over the observed time range, consistent with the model’s hypothesized positive lower bound on effective metabolic rate.

### Progressive nutrient depletion alters the physiological determinants of persistence

The HB101 experiments also allowed us to examine the physiological determinants of persistence from exponential growth to prolonged stationary phase. The most striking inferred changes were reduced metabolic heterogeneity and increased baseline recovery requirements (Table 4). Interpreting the inferred differences in metabolic activity and workload assumes a common minimum effective metabolic rate across culture ages. Between 3 and 101 h, the inferred mean effective metabolic rate decreased from approximately 89 to 1.4 times the assumed minimum rate. Because λ determines both the mean and dispersion of metabolic rate, this change implies a pronounced narrowing of the rate distribution toward its lower bound. Meanwhile, baseline workload increased from 7 ± 5 to 192 ± 10 min, whereas mean excess recovery workload increased by only about 21%, from 159 ± 9 to 191 ± 6 min, both expressed as recovery time at the minimum metabolic rate. Importantly, the ratio of baseline to mean excess workload (*w*_0_μ) is independent of the minimum metabolic rate. This ratio increased approximately 22-fold between 3 and 101 h, indicating that baseline workload becomes more important relative to excess workload during nutrient depletion, even if the minimum metabolic rate changes.

Consistent with these changes, survival shifted from a rapid initial decline followed by a prolonged persistence tail at 3 h to a pronounced initial recovery delay at 101 h (Fig. 5A).

Although the 3- and 52-h cultures exhibited broadly biphasic killing patterns, the inferred early killing timescales were shorter than the sampling interval, precluding resolution of a distinct early exponential regime. At 101 h, all three replicate estimates of λ exceeded one, consistent with the predicted absence of a distinct intermediate power-law regime. Progressive nutrient depletion greatly increased the fraction of cells that survived antibiotic exposure, but had relatively little effect on the rate of late killing. Assuming a common metabolic lower bound, the fitted changes suggest that increased persistence arises primarily from a shift toward a more uniformly low-activity population and greater baseline workload. Although these physiological changes remain to be independently validated, the results reveal a testable distinction between the factors that determine how many cells persist and those that determine the characteristic duration of persistence.

## Discussion

A central challenge in understanding bacterial lag and persistence is reconciling diverse molecular mechanisms with recurring patterns of population recovery and survival. Whereas previous work established that lag-time distributions can account for antibiotic survival (Şimşek and Kim, 2019), our framework addresses how these distributions emerge from cellular physiology and how their determinants differentially influence persistence level and duration. We show that continuous heterogeneity in metabolic rate and recovery workload can generate broad lag-time distributions, biphasic killing, delayed antibiotic killing and prolonged survival. Agreement with single-cell microscopy, colony-appearance and time-kill data suggests that these distinct population-level phenomena can emerge from common physiological principles.

Our framework complements the traditional view of persistence as a switch between normal and persister states. Long-lag cells and long-lived persisters can arise naturally from the extreme tail of continuous physiological variation, without requiring a discrete persister state or a specialized persistence program. This interpretation does not exclude phenotypic switching or diminish the importance of the molecular mechanisms that influence persistence. Rather, it suggests how diverse molecular pathways may converge on common physiological determinants. For example, metabolic suppression, depletion of biosynthetic machinery and cellular damage may all prolong recovery, but through different effects on metabolic rate and workload. The operational distinction between persistence and tolerance (Balaban et al., 2019) also need not imply different mechanisms: biphasic and delayed killing can arise within the same framework. This shifts the explanatory focus from individual persistence pathways to the physiological properties through which they influence survival.

Our model predicts that power-law-like lag-time distributions need not extend indefinitely. Our extended HB101 experiments favor the predicted exponential cutoff over a persistent power-law tail, helping reconcile the observations of Şimşek and Kim (2019) with the approximately exponential persistence tails commonly observed in antibiotic time-kill experiments. Nevertheless, gamma and lognormal models remain competitive under some conditions (Tables 1 and S1). Nonlinear survival dynamics, including shoulders and prolonged tails, have long been described by Weibull and related models in predictive food microbiology (Geeraerd et al., 2000; Mafart et al., 2002; van Boekel, 2002; Coroller et al., 2006). The distinctive contribution of MaxEnt is not a unique statistical fit but an experimentally testable physiological explanation linking recovery and survival.

In our model, the exponential cutoff arises from a positive metabolic lower bound and an exponential distribution of excess recovery workload. Although other mechanisms may generate similar tails, our findings are consistent with the hypothesis that recoverable cells retain a minimum capacity for physiological recovery. The bound may reflect a physiological limit of culturability rather than a universal minimum metabolic activity among viable cells, linking persistence conceptually to the viable but nonculturable (VBNC) state. This interpretation is consistent with the proposed continuum between persistence and deeper states of dormancy (Ayrapetyan et al., 2018) and motivates experimental investigation of the physiological boundary between recoverable and nonculturable cells.

Perhaps the most biologically informative prediction is that the physiological determinants of persistence level and duration need not coincide. Reduced metabolic activity is widely associated with increased antibiotic persistence (Balaban et al., 2004; Conlon et al., 2016; Manuse et al., 2021). Mean metabolic rate and baseline workload strongly influence early killing and the surviving fraction, whereas the asymptotic timescale is determined by mean excess recovery workload, expressed as recovery time at the minimum metabolic rate. Consequently, a factor that increases the number of persisters need not proportionately increase their characteristic survival timescale.

The HB101 experiments illustrate this distinction. The fits suggest that nutrient depletion reduces mean metabolic activity relative to its assumed lower bound and compresses metabolic heterogeneity. Under the common-lower-bound assumption, a population initially displaying broad variation in activity shifts toward more uniformly low activity and greater baseline workload. Notably, two findings are independent of this assumption: the pronounced increase in baseline workload relative to mean excess workload and the modest change in the persistence timescale. Nutrient depletion can thus markedly increase persistence without proportionately extending its duration. More broadly, different genetic and environmental perturbations may produce similar increases in persistence through distinct changes in recovery physiology. Distinguishing these changes may be more informative than comparing survival at a single exposure time.

The framework may also have broader predictive power. Because metabolic rate and workload are general physiological properties rather than organism-specific pathways, it may apply across species, genetic backgrounds and environments. Colony-appearance data from *E. coli* (Gram-negative) and *L. innocua* (Gram-positive) provide initial cross-species support. Predicting published ampicillin survival from independently fitted lag-time distributions illustrates the link between recovery and persistence. A more stringent test is to predict both distributions from independent measurements of cellular physiology, without fitting lag-time or survival data.

Several limitations warrant consideration. Limited temporal resolution of the single-cell microscopy data and post-lag growth in colony-appearance measurements limit the identifiability of individual physiological parameters. Extended time-kill data better constrain persistence tail but do not necessarily identify all parameters independently. The model assumes a common positive lower bound on effective metabolic rate across physiological conditions and independence between metabolic rate and recovery workload. The common lower bound reflects our hypothesis that cells recovering under identical conditions require a conserved minimum physiological capacity, regardless of prior history. This assumption enables comparisons of normalized metabolic rates and workloads across conditions. However, lag-time and survival distributions alone cannot establish the bound’s absolute value or invariance, and changes in it could alter the interpretation of inferred parameters. Direct measurements of metabolic activity and recovery requirements, ideally paired with single-cell lag times, are therefore essential for testing the model’s assumptions and predictions. Extending the framework to antibiotics whose killing is not tightly coupled to growth resumption will require accounting for their distinct modes of action.

Our framework quantitatively links cell-to-cell physiological variation to population-level recovery and survival, offering a unifying perspective on mechanistically diverse processes and generating testable predictions about persistence level and duration. More generally, this approach illustrates how complex microbial phenotypes can emerge from physiological heterogeneity without modeling every molecular process.

## Materials and Methods

### Published datasets

Grouped single-cell growth-resumption data and normalized CFU measurements from three biological replicates were obtained from the supplementary datasets for Figs. 2A and 1, respectively, of Şimşek and Kim (2019). The independently measured mean post-resumption killing delay (102 min) came from their separate assay of ampicillin killing of growing cells (SI Appendix, Fig. S2). The *E. coli* colony-appearance counts for 0–3 days of starvation were provided by the authors of the original ScanLag study (Levin-Reisman et al., 2010). Original counts and sampling times were retained.

### Colony-appearance assays

*Listeria innocua* strain DUP-104 cultures were initiated from frozen bead stocks and grown in brain heart infusion (BHI) broth at 37 °C with shaking at 200 rpm. Colony appearance was measured in cultures incubated for 15, 19 and 22 h. *L. innocua* cultures were serially diluted in phosphate-buffered saline and plated on BHI agar, targeting approximately 100–500 colonies per plate. Colony development was recorded with a flatbed scanner at 5-min intervals until 2,750 min. Agar composition, plate thickness and incubation temperature were held constant across conditions. Colony appearance time was defined as the first frame in which a colony size exceeded 10 pixels. Images were segmented with ScanLag (Levin-Reisman et al., 2014), and artifacts or misidentified objects were removed manually.

### Model fitting and comparison for grouped single-cell data

We fitted the MaxEnt lag-time distribution and a continuous, normalized exponential–power-law comparator (Supporting Texts S1 and S3) jointly to Data 1 and Data 3 using the original unequal-width imaging intervals. Gamma and lognormal distributions were evaluated with the same joint conditional interval likelihood. The last reported times were 1,188 and 1,220 min, respectively. Data 2 contained 551 recovery events in four reported intervals extending to 120 min and was excluded from the broad-distribution fit. Because the actual acquisition endpoints and counts of cells not observed to resume growth were unavailable, we conditioned on recovery by the last reported time in each dataset.

If *F* is the model cumulative distribution and *n*_i_ is the count in interval (*t*_i−1_, *t*_i_], the probability of a recorded event in that interval, conditional on recovery by time *t*_m_, is

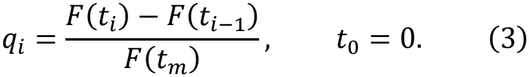

For each model, we maximized the combined conditional multinomial likelihood with one parameter set shared across experiments. We compared models using nominal AIC; differences are descriptive given parameter coupling and limited temporal resolution. Numerical optimization details are provided in Supporting Text S4.

### Colony-appearance model and fitting

Colony appearance time is the sum of a founding cell’s lag time and the post-lag growth time required to reach the imaging detection threshold. Assuming that lag times and normally distributed post-lag growth times are independent, the appearance-time density is the convolution

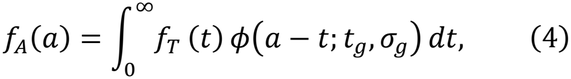

where *f* is the MaxEnt lag-time density (Supporting Text S1) and ϕ is the normal density with mean growth time *t*_g_ and standard deviation σ_g_. We fitted this five-parameter model separately for each condition by interval-based maximum likelihood, using 30-min intervals for *E. coli* and 5-min intervals for *L. innocua*. Likelihoods were conditional on appearance within the respective observation window; for *L. innocua*, observations were pooled across six plates per culture age, with an endpoint of 2,750 min. We assessed agreement using predicted counts, rank-ordered appearance times and a descriptive R^2^ on log-transformed ranked times. Numerical integration, interval conventions and optimization are detailed in Supporting Text S4.

### Prediction and fitting of published time-kill data

In the published ampicillin experiments, killing occurs not immediately after growth resumption. Following Şimşek and Kim (2019), we represented this fixed post-resumption killing delay by Δ, distinct from the baseline physiological workload *w*_0_. If the time of death is *T* + Δ, the viable fraction at exposure time *t* is

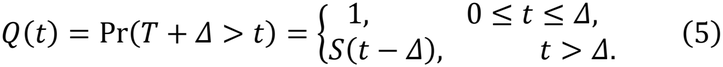

We first predicted antibiotic survival from the joint microscopy fits and the independently measured delay of 102 min, without estimating parameters from CFU measurements. We then fitted each model directly to the CFU data, with shared parameters across three biological replicates. Predictions were normalized to each replicate’s first reported sampling time. We fitted the 27 non-reference observations by minimizing squared log_10_ residuals, equivalent to a Gaussian working likelihood with common log-scale variance, and assessed model agreement by log_10_ RMSE (Supporting Text S4).

### HB101 ampicillin time-kill assays

*E. coli* HB101 cultures were grown in LB at 37 °C and sampled after 3, 52 and 101 h of incubation. For each age, three biological replicates were subjected to ampicillin (100 μg/mL) time-kill assays, and CFU/mL values were normalized to each replicate’s time-zero value. Sampling continued for up to 1,500 min (3 and 52 h) or 2,100 min (101 h). HB101 carries the *recA13* allele, limiting the RecA-dependent SOS response that can delay β-lactam killing (Miller et al., 2004). Time-lapse microscopy of exponentially growing cells indicated that killing began within 5 min of ampicillin exposure, supporting the approximation of negligible post-resumption killing delay in HB101.

### HB101 model fitting and tail comparison

We used the MaxEnt survival function (Eq. 2) with negligible post-resumption killing delay. Because colonies were enumerated after 12 h of incubation on agar plates, we incorporated a finite recovery window (*D* = 720 min). We approximated the fraction of cells capable of forming countable colonies within this window by the interval probability *S*(*t*) − *S*(*t* + *D*), representing cells that survive antibiotic exposure and resume growth within the subsequent recovery period. The recovery window thus reflects the colony-enumeration protocol, not a limit on antibiotic exposure. We fitted each biological replicate separately using a Gaussian working likelihood for natural-log survival residuals. We summarized fitted curves by pointwise geometric means and derived physiological quantities by arithmetic means ± SD across the three replicates.

To compare late-time dynamics, we fitted the same positive CFU observations after 180 min of exposure using the MaxEnt late-time form and the comparator’s power-law branch. Both models included the same finite recovery window. Gamma and lognormal survival distributions were also evaluated using the same window and replicate-specific amplitudes (Table S1). Shape parameters were shared across replicates within each culture age, with separate amplitudes accounting for normalization and overall differences in survival. We minimized squared natural-log residuals and assessed relative model agreement using nominal AIC (Supporting Text S4).

## Acknowledgements

We thank Levin-Reisman and colleagues for kindly sharing the *E. coli* ScanLag colony-appearance data used in this study.

## Supporting Text

### S1. Derivation of the MaxEnt lag-time distribution

We assume that the effective metabolic rate ε and the recovery workload *W* vary independently between cells. Normalizing the fixed lower bound of ε to one and specifying a mean metabolic rate, the maximum-entropy distribution of ε is

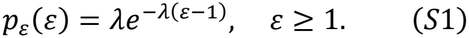

The mean rate is 1 + 1/λ. We decompose workload as *W* = *w*_0_ + *W*_v_, where *w*_0_ is a condition-specific baseline workload common to cells and *W*_v_ is a nonnegative excess workload. Given the mean excess workload, the corresponding maximum-entropy density is

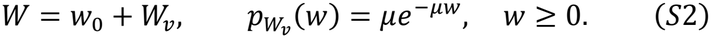

The mean and standard deviation of excess workload are both 1/μ; the mean total workload is *w*_0_ + 1/μ. With *T* = *W*/ε (Eq. 1), the conditional survival probability given ε is one when ε*t* is at most *w*_0_ and exp[−μ(ε*t* − *w*_0_)] otherwise. Integrating over ε with the density in Eq. S1 gives the unconditional survival function in Eq. 2. For positive *t* less than *w*_0_, the integration splits at ε = *w*_0_/*t*; for *t* ≥ *w*_0_, only the exponential term is required. The cumulative lag-time distribution *F*(*t*) = 1 − *S*(*t*) is

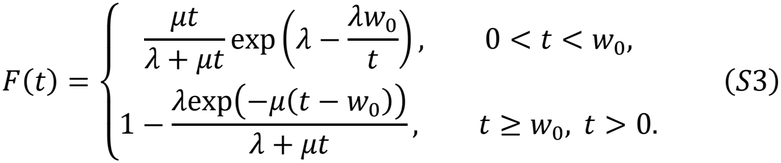

For nonpositive time, *F*(*t*) = 0. Differentiating Eq. S3 gives the lag-time density

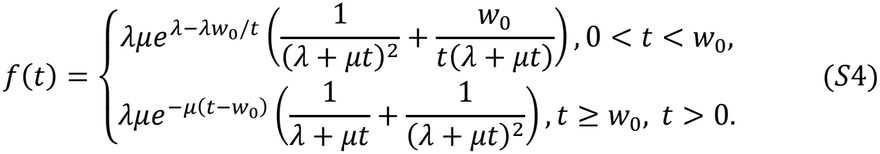

The density is continuous at *t* = *w*_0_ for positive *w*_0_. The two mathematical branches reflect the bounds on physiological quantities, not separate cell classes. Increasing λ reduces mean effective metabolic rate; increasing *w*_0_ increases baseline workload; decreasing μ increases the mean and standard deviation of excess workload. Each change tends to lengthen individual-cell lag times when the other parameters are held fixed.

### S2. Intermediate power-law behavior and the persistence timescale

For *t* ≥ *w*_0_, when λ ≪ 1 and λ/μ ≪ *t* ≪ 1/μ, the second term in parentheses in the late-time density (Eq. S4) dominates and its exponential factor is approximately one. The density then approaches an inverse-square power law:

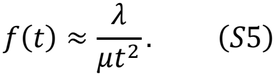

This intermediate regime becomes observable only if the relevant timescales are sufficiently separated. For example, when λ is of order one or larger, the separation λ/μ ≪ *t* ≪ 1/μ cannot occur. At sufficiently long times the first term in parentheses dominates and the density approaches

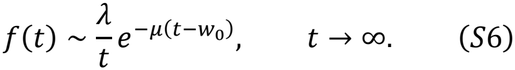

The positive lower bound on effective metabolic rate, together with the exponential excess workload distribution, produces a terminal exponential cutoff (with an algebraic prefactor). For immediate killing upon resumption, the instantaneous population killing rate is *h*(*t*) = −d ln *S*(*t*)/d*t*. For *t* ≥ *w*_0_, Eq. 2 gives

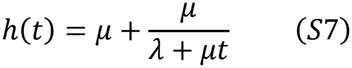

If λ ≪ 1 and the baseline workload is negligible relative to λ/μ, the early rate is approximately μ(1 + 1/λ), the intermediate rate decreases approximately as 1/*t*, and the tail killing rate approaches μ (Table 2). A substantial baseline workload can give rise to an initial recovery delay. The limiting rate μ implies a characteristic persistence timescale 1/μ, independent of λ and baseline workload under the model assumptions and fixed normalization of the minimum effective metabolic rate.

### S3. Continuous exponential–power-law comparator

For comparison with the MaxEnt model, we used the following continuous, normalized exponential–power-law density:

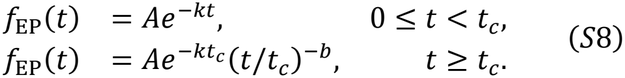

where *k* and tc are positive and *b* exceeds one. The normalization constant is

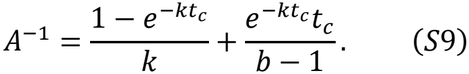

The cumulative distribution was evaluated over the original bins using the same joint conditional likelihood as the MaxEnt model. The fitted joint transition time (98.7 min) fell within the 84–105 min interval of Data 1 and the first interval of Data 3. Given the limited temporal resolution, this estimate should not be interpreted as a precisely resolved physiological transition. The transition parameter describes a change in functional form rather than necessarily a discrete biological state.

### S4. Numerical fitting and model assessment Grouped single-cell recovery data

Joint fits were performed in SciPy using differential evolution followed by local refinement, with four random seeds (12, 21, 55 and 101). The variables were log-transformed: λ, λ*w*_0_ and μ for MaxEnt, and *k*, *b* − 1 and *t*_c_ for the comparator. Bounds were 10^−10^–10^3^, 10^−10^–10^5^ min and 10^−10^–10^3^ min^−1^ for MaxEnt; and 10^−7^–10 min^−1^, 10^−5^–50 and 10^−3^–10^5^ min for the comparator. To check for local optima, we also stratified searches by the imaging-interval boundaries of the baseline workload for MaxEnt and the transition time for the comparator, refining the best candidates. We retained the solution with the lowest negative log likelihood. The joint MaxEnt fit increased the negative log likelihood by 0.40 relative to separate fits while reducing the nominal parameter count from six to three. AIC was calculated as twice the nominal number of fitted parameters minus twice the maximized log likelihood (Akaike, 1974). Combinatorial constants common to the competing models were omitted. Gamma and lognormal models were fitted with the same joint conditional likelihood using multistart differential evolution.

#### Colony-appearance distributions

The *E. coli* grid labels were treated as centers of 30-min bins with lower edges truncated at zero. The corresponding final grid upper edges (4,305 min for day 0 and 4,335 min for days 1–3) were taken as conditioning endpoints because acquisition metadata were unavailable. In *L. innocua*, a first detection at frame time *t* was assigned to the 5-min interval ending at *t*; we pooled six plates per culture age and retained colonies with recorded growth times greater than 4 and less than 400 min, following the original filter. The endpoint was 2,750 min for all three culture ages. Neither dataset included counts of viable founding cells remaining undetected, so fitting was conditional on appearance within the respective window. Colony counts were not treated as independent biological replicates.

The appearance-time cumulative distribution *H*(*a*) was computed by integrating the exact lag-time cumulative distribution (Eq. S3) at *a* minus growth time against the normal growth-time density. We used composite Gauss–Legendre quadrature over standardized growth times from −10 to 10, subdividing at the lag-distribution branch boundary and characteristic lag timescales. Interval probabilities were differences in *H* at interval edges divided by *H*(*U*) − *H*(0), where *U* is the analysis endpoint. We evaluated cumulative and survival functions separately for numerical stability.

We used multistart bounded L-BFGS-B optimization in SciPy for log-transformed λ, λ/μ, λ*w*_0_ and σ_g_, and the scaled mean growth time *t*_g_/100. Bounds on the first three quantities were 10^−7^–100, 10^−4^–10^5^ min and 10^−5^–10^5^ min. Defining spread as the greater of the observed interquartile range and 15 min, the lower bound on mean growth time was the greater of zero and the smallest interval center minus six times the spread; the upper bound was the median plus 200 min. The standard deviation ranged from 2 min to the greater of 200 min and four times the spread. Each condition used 20 fixed or randomized starting points and 10 additional starting points derived from previous fits. Quadrature used 16 nodes per segment for initial optimization, 32 for refinement of the three best solutions, and 64 for verification of the final negative log likelihood (agreement within 0.01 units). We retained the best solution found.

Predicted histogram counts were the fitted conditional interval probabilities multiplied by the observed number of colonies. Observed ranked times were the interval centers and fitted ranked times were the corresponding conditional quantiles at plotting positions (*j* − 0.5)/*n* for ascending rank *j* and total count *n*. The descriptive goodness-of-fit statistic R^2^ was one minus the ratio of the sum of squared differences between observed and fitted log_10_ times to the sum of squared deviations of the observed log_10_ times from their mean. Histograms display the central 98% of the observations with a two-bin margin; rank plots include all colonies.

#### Published ampicillin survival data

Survival predictions were based on the unconditioned lag-time survival functions (Eq. 2 for MaxEnt and the complement of the comparator cumulative distribution), shifted by Δ (Eq. 5). The supplement reports first-sample CFU ratios of one (23–26 min). Thus, predicted ratios were *Q*(*t*)/*Q*(*t*_r,ref_), using the first reported time in replicate *r* as the reference. The denominator is one when the killing delay exceeds every reference time. We used all observations from three replicates (11, 11 and 8 time points), excluding the three reference ratios from the fitting objective because they are fixed by normalization; we retained all other values, including ratios above one. We also evaluated fits with Δ = 0 as a sensitivity analysis. Because measurements normalized to the same reference share uncertainty and counting variances were unavailable, the Gaussian working likelihood and log_10_ RMSE are descriptive.

We optimized log-transformed λ, λ/μ and λ*w*_0_ using broad bounds of 10^−10^–10^3^, 10^−8^–10^5^ min and 10^−10^–10^5^ min, respectively. Comparator bounds were as above; when estimated, Δ varied from 0 to 200 min. We used SciPy differential evolution with four random seeds (12, 21, 55 and 101) across the broad bounds and three narrower search regions per model, and refined the best candidates and previous fitted estimates with bounded nonlinear least squares. We retained the lowest residual sum of squares; substantially different parameter combinations with comparable objectives indicate practical nonidentifiability.

#### HB101 survival and tail-model comparisons

For each biological replicate, the MaxEnt model was fitted by minimizing squared natural-log survival residuals. To account for the finite colony recovery window, survival was modeled using the unscaled interval probability *S*(*t*) − *S*(*t* + *D*), where *D* = 720 min, the plate incubation period before enumeration. Figure 5A shows the pointwise geometric means of replicate-specific predictions over the shared observation period. Physiological quantities were calculated from individual replicate parameter estimates before averaging.

To compare late-time dynamics, we analyzed observations after 180 min of exposure (29, 30 and 36 observations for the 3-, 52- and 101-h cultures, respectively). All recorded CFU measurements were positive, and no observations were excluded on the basis of zero colony recovery. In this region, MaxEnt survival is proportional to exp(−*μt*)/(*a* + *t*), where *a* = *λ*/*μ*, whereas survival under the power-law branch of the exponential–power-law model is proportional to *t*^−*α*^, where *α* = *b* − 1 > 0 (Supporting Text S3). Accounting for the finite recovery window gives:

MaxEnt:

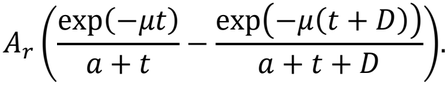

Exponential–power law:

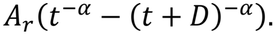

Within each culture age, shape parameters were shared across biological replicates, while replicate-specific amplitudes (*A_r_*) absorbed normalization and differences in overall survival levels, including the contribution of baseline workload in the MaxEnt model. Parameters were estimated by minimizing squared natural-log residuals using multistart bounded least-squares optimization for the MaxEnt model and bounded scalar optimization for the exponential–power-law model. A common residual variance was estimated by maximum likelihood for each model and culture age. Nominal AIC included all estimated shape parameters, replicate-specific amplitudes and residual variance (*K* = 6 for MaxEnt and *K* = 5 for the exponential–power-law model). Figure 5B shows the geometric means of replicate-specific predictions. AIC differences were interpreted descriptively given the shared normalization within replicates and limited identifiability of individual shape parameters.

To assess the influence of the finite recovery window, we repeated the tail fits without the interval correction, re-estimating model parameters and replicate-specific amplitudes while retaining the same observations, likelihood and parameter counts. For gamma and lognormal tail comparisons, we computed the recovery-window probabilities by Gauss–Legendre quadrature and used multistart differential evolution with replicate-specific log-amplitudes profiled analytically.

**Table S1.** Comparison of models fitted to HB101 late-time survival data.

| **Model** | **3 h** | **52 h** | **101 h** |
|---|---|---|---|
| MaxEnt | 0 | 0 | 0 |
| Gamma | 0.13 | 7.35 | 2.55 |
| Lognormal | 4.11 | 0.55 | 17.63 |
| Exponential–power law | 43.14 | 90.05 | 88.92 |

*Note:* Values are nominal ΔAIC relative to MaxEnt for each culture age (positive values favor MaxEnt). All fits incorporate the 720-min colony recovery window and replicate-specific amplitudes. AIC differences are descriptive, particularly given near-boundary parameter estimates.

## References

Akaike, H. (1974). A new look at the statistical model identification. IEEE Transactions on Automatic Control 19, 716–723.

Ayrapetyan, M., Williams, T., and Oliver, J. D. (2018). Relationship between the viable but nonculturable state and antibiotic persister cells. Journal of Bacteriology 200, e00249–18.

Balaban, N. Q., Merrin, J., Chait, R., Kowalik, L., and Leibler, S. (2004). Bacterial persistence as a phenotypic switch. Science 305, 1622–1625.

Balaban, N. Q., Helaine, S., Lewis, K., Ackermann, M., Aldridge, B., Andersson, D. I., Brynildsen, M. P., Bumann, D., Camilli, A., Collins, J. J., Dehio, C., Fortune, S., Ghigo, J.-M., Hardt, W.-D., Harms, A., Heinemann, M., Hung, D. T., Jenal, U., Levin, B. R., Michiels, J., Storz, G., Tan, M.-W., Tenson, T., Van Melderen, L., and Zinkernagel, A. (2019). Definitions and guidelines for research on antibiotic persistence. Nature Reviews Microbiology 17, 441–448.

Baranyi, J. (2002). Stochastic modelling of bacterial lag phase. International Journal of Food Microbiology 73, 203–206.

Baranyi, J., and Roberts, T. A. (1994). A dynamic approach to predicting bacterial growth in food. International Journal of Food Microbiology 23, 277–294.

Bertrand, R. L. (2019). Lag phase is a dynamic, organized, adaptive, and evolvable period that prepares bacteria for cell division. Journal of Bacteriology 201, e00697–18.

Cesar, S., Willis, L., and Huang, K. C. (2022). Bacterial respiration during stationary phase induces intracellular damage that leads to delayed regrowth. iScience 25, 103765.

Conlon, B. P., Rowe, S. E., Gandt, A. B., Nuxoll, A. S., Donegan, N. P., Zalis, E. A., Clair, G., Adkins, J. N., Cheung, A. L., and Lewis, K. (2016). Persister formation in *Staphylococcus aureus* is associated with ATP depletion. Nature Microbiology 1, 16051.

Coroller, L., Leguerinel, I., Mettler, E., Savy, N., and Mafart, P. (2006). General model, based on two mixed Weibull distributions of bacterial resistance, for describing various shapes of inactivation curves. Applied and Environmental Microbiology 72, 6493–6502.

De Martino, D., Andersson, A. M. C., Bergmiller, T., Guet, C. C., and Tkačik, G. (2018). Statistical mechanics for metabolic networks during steady state growth. Nature Communications 9, 2988.

Dupont, C., and Augustin, J.-C. (2009). Influence of stress on single-cell lag time and growth probability for *Listeria monocytogenes* in half Fraser broth. Applied and Environmental Microbiology 75, 3069–3076.

Fridman, O., Goldberg, A., Ronin, I., Shoresh, N., and Balaban, N. Q. (2014). Optimization of lag time underlies antibiotic tolerance in evolved bacterial populations. Nature 513, 418–421.

Geeraerd, A. H., Herremans, C. H., and Van Impe, J. F. (2000). Structural model requirements to describe microbial inactivation during a mild heat treatment. International Journal of Food Microbiology 59, 185–209.

Harms, A., Maisonneuve, E., and Gerdes, K. (2016). Mechanisms of bacterial persistence during stress and antibiotic exposure. Science 354, aaf4268.

Jaynes, E. T. (1957). Information theory and statistical mechanics. Physical Review 106, 620–630.

Kiviet, D. J., Nghe, P., Walker, N., Boulineau, S., Sunderlikova, V., and Tans, S. J. (2014). Stochasticity of metabolism and growth at the single-cell level. Nature 514, 376–379.

Kussell, E., Kishony, R., Balaban, N. Q., and Leibler, S. (2005). Bacterial persistence: A model of survival in changing environments. Genetics 169, 1807–1814.

Levin-Reisman, I., Gefen, O., Fridman, O., Ronin, I., Shwa, D., Sheftel, H., and Balaban, N. Q. (2010). Automated imaging with ScanLag reveals previously undetectable bacterial growth phenotypes. Nature Methods 7, 737–739.

Levin-Reisman, I., Fridman, O., and Balaban, N. Q. (2014). ScanLag: High-throughput quantification of colony growth and lag time. Journal of Visualized Experiments 89, e51456.

Lewis, K. (2007). Persister cells, dormancy and infectious disease. Nature Reviews Microbiology 5, 48–56.

Mafart, P., Couvert, O., Gaillard, S., and Leguerinel, I. (2002). On calculating sterility in thermal preservation methods: application of the Weibull frequency distribution model. International Journal of Food Microbiology 72, 107–113.

Manuse, S., Shan, Y., Canas-Duarte, S. J., Bakshi, S., Sun, W.-S., Mori, H., Paulsson, J., and Lewis, K. (2021). Bacterial persisters are a stochastically formed subpopulation of low-energy cells. PLOS Biology 19, e3001194.

Miller, C., Thomsen, L. E., Gaggero, C., Mosseri, R., Ingmer, H., and Cohen, S. N. (2004). SOS response induction by β-lactams and bacterial defense against antibiotic lethality. Science 305, 1629– 1631.

Moreno-Gámez, S., Kiviet, D. J., Vulin, C., Schlegel, S., Schlegel, K., van Doorn, G. S., and Ackermann, M. (2020). Wide lag time distributions break a trade-off between reproduction and survival in bacteria. Proceedings of the National Academy of Sciences USA 117, 18729–18736.

Pu, Y., Li, Y., Jin, X., Tian, T., Ma, Q., Zhao, Z., Lin, S.-Y., Chen, Z., Li, B., Yao, G., Leake, M. C., Lo, C.-J., and Bai, F. (2019). ATP-dependent dynamic protein aggregation regulates bacterial dormancy depth critical for antibiotic tolerance. Molecular Cell 73, 143–156.e4.

Şimşek, E., and Kim, M. (2019). Power-law tail in lag time distribution underlies bacterial persistence. Proceedings of the National Academy of Sciences USA 116, 17635–17640.

Van Boekel, M. A. J. S. (2002). On the use of the Weibull model to describe thermal inactivation of microbial vegetative cells. International Journal of Food Microbiology 74, 139–159.

Van den Bergh, B., Fauvart, M., and Michiels, J. (2017). Formation, physiology, ecology, evolution and clinical importance of bacterial persisters. FEMS Microbiology Reviews 41, 219–251.

Vulin, C., Leimer, N., Huemer, M., Ackermann, M., and Zinkernagel, A. S. (2018). Prolonged bacterial lag time results in small colony variants that represent a sub-population of persisters. Nature Communications 9, 4074.

